# Contrasting biogeographic patterns of *Sebastes* rockfishes and broader fish assemblages along northern Japan

**DOI:** 10.64898/2026.12.16.774468

**Authors:** Tetsu Yatsuyanagi, Takashi Kanbe, Masayuki K. Sakata, Hiroki Mizumoto, Shoko Inoue, Hitoshi Araki

## Abstract

**Aim:** Spatial structure of marine fish assemblages is usually examined at the community level, potentially obscuring biogeographic patterns within groups of closely related species. Focusing on *Sebastes* rockfishes along the northern Japanese coast, we asked (1) how *Sebastes* assemblages are geographically structured and whether this structure differs from that of the broader fish assemblage, and (2) whether local environmental factors are associated with *Sebastes* species richness.

**Location:** Northern Japanese coasts across the Tsugaru Strait, facing the Sea of Japan, the Pacific Ocean and the Sea of Okhotsk.

**Taxon:** Rockfishes (genus *Sebastes*).

**Methods:** We surveyed 49 nearshore sites using environmental DNA (eDNA) metabarcoding with the fish-universal MiFish and *Sebastes*-specific MiSebastes-J assays. Four spatial representations (latitude, Tsugaru Strait separation, ocean-current systems and regional divisions) were compared using multivariate analyses of assemblage composition. Associations between operational taxonomic unit (OTU) richness and environmental variables were examined using generalized linear models.

**Results:** MiSebastes-J detected 14 *Sebastes* OTUs at 43 of the 49 sites. A significant compositional discontinuity was detected near the Tsugaru Strait in both assemblages (*p* < 0.001), with the strait explaining 3.2 times as much compositional variation in the *Sebastes* assemblage as in the total fish assemblage. In contrast, the boundary between the Tsushima Warm Current and Oyashio Current systems was significant only for the total fish assemblage (*p* = 0.010). *Sebastes* OTU richness was positively associated with the mean water depth surrounding each sampling site, whereas no significant association was found for total fish richness.

**Main conclusions:** The Tsugaru Strait represents a major biogeographic boundary for *Sebastes*, with a weaker corresponding pattern in the broader fish assemblage. Locally, *Sebastes* richness was positively associated with water depth. These findings suggest that the strength of biogeographic patterns depends on taxonomic scope and that genus-specific eDNA metabarcoding can uncover patterns obscured at the community level.

## 1. Introduction

Marine environments are often considered open systems with high dispersal potential and few conspicuous barriers, leading to the expectation that population genetic structure in marine organisms is weak, particularly where pelagic larvae promote gene flow over broad areas (Palumbi, 1994). However, growing evidence shows that currents and regional seascapes can impose persistent population structure by shaping connectivity, demography, and selection (Galarza et al., 2009; Schunter et al., 2011). Similar processes are expected at the community level, where oceanographic conditions, seascape features, and environmental gradients can generate non-random spatial patterns in species composition (Olds et al., 2012). Nevertheless, the processes generating spatially structured marine fish assemblages remain poorly understood, particularly among groups of closely related species that share evolutionary histories and ecological traits. Although coral reef fishes and some coastal systems have been examined in detail (Olds et al., 2012), few studies have examined assemblage structure at a sufficiently fine taxonomic resolution to evaluate biogeographic patterns among closely related species. Consequently, it remains unclear whether such patterns differ from those observed at the broader community level.

Rockfishes (genus *Sebastes*) form one of the most species-rich radiations among marine fishes, with more than 110 species concentrated in the North Pacific (Kolora et al., 2021; Rabosky et al., 2018). Ecological traits of the genus, such as strong site fidelity (Jorgensen et al., 2006; Mitamura et al., 2009) and viviparity (Wourms, 1991), may influence dispersal and spatial distributions. In the northeastern Pacific (NEP), studies have revealed depth-associated differentiation among cryptic congeners (Behrens et al., 2021; Hyde et al., 2008; Ingram, 2011), phylogeographic structure along coastlines (Burford, 2009; Hess et al., 2014), and variation in population structure among co-occurring nearshore species (Buonaccorsi et al., 2005; Wray et al., 2025). Studies in the northwestern Pacific (NWP) are fewer, but Pleistocene sea-level fluctuations have been implicated in allopatric divergence between the ancestors of currently sympatric species (Muto & Kai, 2023). Across regions, however, assemblage-level studies with species-level taxonomic resolution remain scarce, partly because they require exhaustive sampling and reliable identification of closely related species whose systematics are still being refined (Ingram & Kai, 2014; Muto et al., 2019). *Sebastes* has undergone rapid diversification, and numerous congeners co-occur along the Japanese coast (Kai, Nakayama & Nakabo, 2003). The genus therefore provides a suitable system for testing whether closely related species exhibit biogeographic boundaries that are distinct from, or more pronounced than, those observed in the broader fish assemblage.

Environmental DNA (eDNA) metabarcoding has emerged as a powerful tool for characterizing aquatic biodiversity across broad spatial scales, as demonstrated by a nationwide Japanese survey that resolved fish community composition across 528 coastal sites (Osada et al., 2026). eDNA surveys have also identified biogeographic breaks in marine assemblages, such as those off northwestern Australia (West et al., 2021) and between the Arabian Sea and the Sea of Oman (DiBattista et al., 2022). Because it relies on simple water sampling rather than exhaustive capture, this approach is particularly well suited to marine environments and enables molecular identification of taxa that are morphologically similar or otherwise difficult to distinguish. In the central California Current, for example, fish-universal eDNA metabarcoding (MiFish, targeting mitochondrial 12S rRNA; Miya et al., 2015) detected more vertebrate taxa than concurrent trawl and visual surveys and revealed differences in assemblages between on-shelf and off-shelf sites and among regions (Closek et al., 2019). Universal primers, however, often cannot distinguish closely related species, a limitation that is particularly acute in *Sebastes*. In the same survey, *Sebastes* was among the most widely detected taxa, yet only one species in a mock community was resolved to the species level, and most *Sebastes* eDNA sequences could be assigned only to the genus level (Closek et al., 2019). To overcome this limitation, the genus-specific primer set MiSebastes, targeting mitochondrial cytochrome *b* (cyt *b*), was developed for rockfishes in the California Current (Min et al., 2021) and has since been applied along the central coast of British Columbia (Acharya-Patel et al., 2024). Studies targeting the mitochondrial control region (D-loop) have extended this approach to the Alaska Current (Ledger et al., 2025) and Puget Sound, where all 28 locally occurring species were distinguishable using reference sequences, and seven were detected in field surveys (Matthews et al., 2025). These studies demonstrate the potential of genus-specific eDNA metabarcoding to resolve closely related rockfish species. However, these applications have been confined to the NEP and, to our knowledge, such enhanced taxonomic resolution has not yet been used to explicitly compare the geographic structure of rockfish assemblages with that of the broader fish assemblage.

Here, we address this gap in northern Japan, a region of the NWP where the biogeography of rockfish assemblages remains largely unexamined. Japanese coastal waters support more than 20 commercially and recreationally important *Sebastes* species, and primers originally designed for NEP assemblages are expected to distinguish many NWP species after optimization. We therefore adapted the MiSebastes primer set for NWP rockfishes in this study (hereafter MiSebastes-J). Along this coast, assemblage composition may change progressively along latitudinal environmental gradients, or it may be structured by discrete geographic or oceanographic features. We focus on two prominent features of this region: the Tsugaru Strait and the contrasting ocean-current systems. The Tsugaru Strait separates the Mainland and Hokkaido, the two largest islands in Japan, and connects the Sea of Japan with the Pacific Ocean. The two major current systems comprise the Tsushima Warm Current and the cold Oyashio Current. Because of the throughflow of the Tsushima Warm Current from the Sea of Japan to the Pacific Ocean and the strait’s relatively shallow sill depth (approximately 140 m), the strait has been regarded as a zone of mixing rather than a strong barrier to shallow-water marine fishes (Kai, Motomura & Matsuura, 2022). The same strait, however, coincides with Blakiston’s Line, a well-established biogeographic boundary for terrestrial fauna (Blakiston, 1883). Whether the strait also marks a biogeographic boundary for particular groups of marine fishes remains unclear. Using eDNA metabarcoding with both MiFish and MiSebastes-J, we compare the spatial structure of *Sebastes* assemblages with that of the total fish assemblage. Specifically, we (1) test whether *Sebastes* assemblage composition is more strongly associated with latitude, geographic boundaries, or oceanographic divisions; (2) assess whether the strength and patterns of spatial structuring differ between *Sebastes* and the total fish assemblage; and (3) examine whether associations between taxon richness and local environmental factors differ between the two assemblages.

## 2. Methods

### 2.1. eDNA collection and extraction

Coastal seawater was collected once at each of 49 sites along the coasts of northern Japan between May and July in 2017–2022 (Figure 1), spanning five sea regions: the Sea of Okhotsk (OK), the Pacific coast of Hokkaido (NP), the Sea of Japan coast of Hokkaido (NJ), the Pacific coast of mainland (SP), and the Sea of Japan coast of mainland (SJ). The surface water was collected with a bucket or dipper from rocky shores or artificial structures such as seawalls, which are suitable for detecting the rockfishes. After each use, the bucket and dipper were soaked in 6% sodium hypochlorite solution for more than 15 min to remove residual DNA. The water sample was filtered on site using a Sterivex^TM^-HV filter cartridge with a pore size of 0.45 µm (Merck Millipore, Burlington, MA, USA) and a sterile single-use 50 mL syringe (TERUMO, Tokyo, Japan). Depending on water turbidity and filter clogging, 500 mL or 1,000 mL of seawater was filtered. After the filtration, 2.0 mL of RNAlater (Thermo Fisher Scientific, Waltham, MA, USA) was added into the cartridge for DNA preservation. At each sampling point, two filter samples were collected as field replicates. In addition, at the end of each sampling day, a field blank was prepared by filtering 500 mL of pure water. All these samples were stored at −80°C until extracted. DNA extractions from the filter samples were conducted using DNeasy Blood and Tissue Kit (QIAGEN, Valencia, CA, USA) and following Yatsuyanagi and Araki (2020) with 100 µL of the final elution volume. An extraction blank consisting of an empty Sterivex^TM^-HV filter cartridge was prepared using the same protocol as field samples. Of the two field replicates collected at each site, one filter was used for DNA extraction, yielding 49 eDNA samples in total.

**FIGURE 1.**
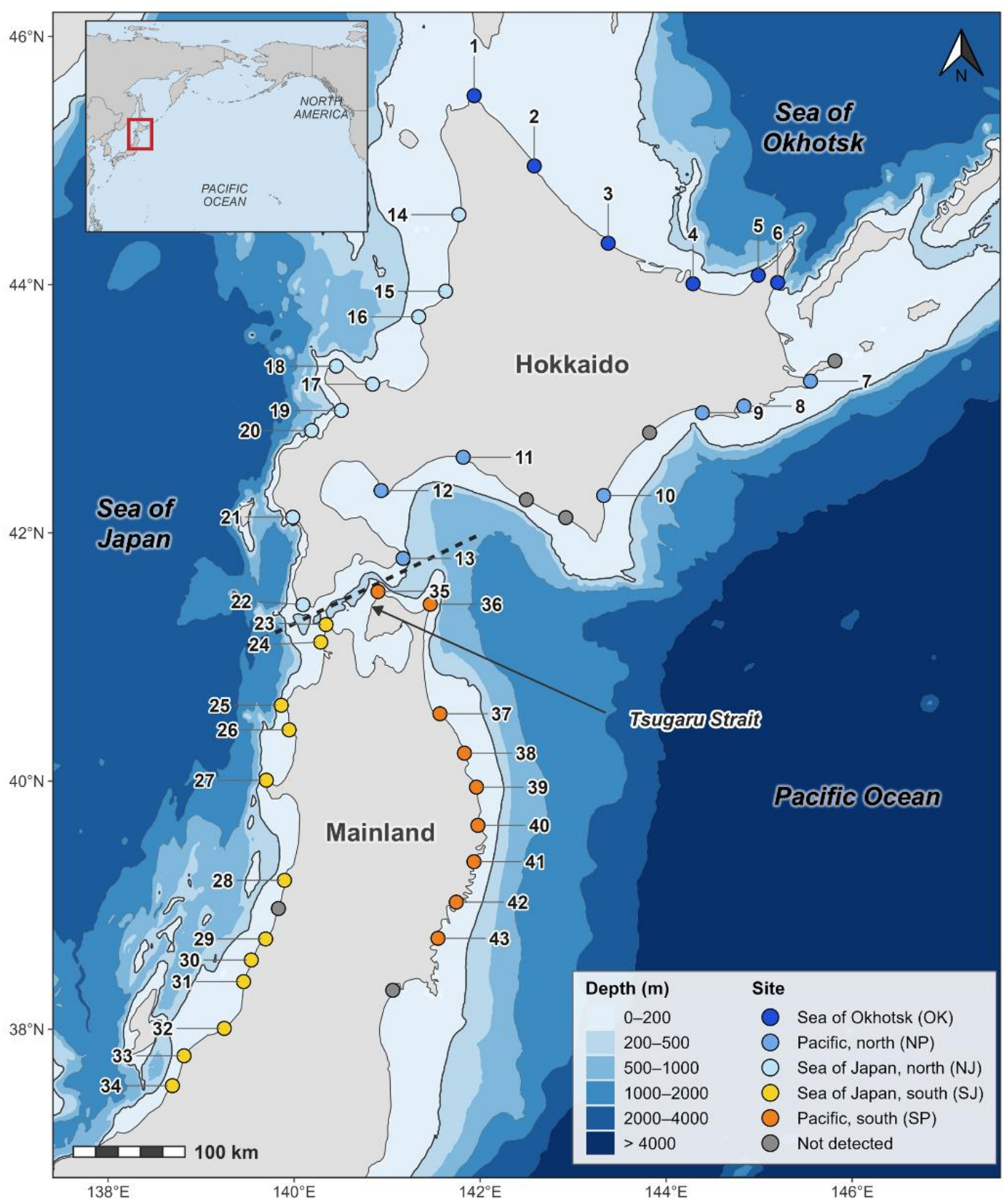
Locations of the 49 sampling sites along the northern Japanese coast.. The colors of the circles indicate five sea regions: the Sea of Okhotsk (OK), Pacific Ocean (Hokkaido: NP, Mainland: SP), and Sea of Japan (Hokkaido: NJ, Mainland: SJ). The six sites where no *Sebastes* eDNA was detected by MiSebastes-J are shown in gray without IDs.

### 2.2. Validation of PCR primers for the genus *Sebastes*

Based on the MiSebastes primer set developed by Min et al. (2021), we conducted a reevaluation of the primer-binding sites by aligning them with DNA sequences (mitochondrial cyt *b* gene) of Japanese rockfish species, because the primer set was originally designed to detect species in NEP. These sequences were retrieved from GenBank at the National Center for Biotechnology Information (NCBI; https://www.ncbi.nlm.nih.gov/genbank/; last accessed in December 2020). Additionally, since the MiSebastes primer set was designed to be used with the touchdown PCR system, we redesigned them to achieve relatively uniform melting-temperature *T*_m_ values on both sides of the primers as “MiSebastes-J”, suitable for use in the standard thermal cycle PCR. Sequences from non-targeted fish including Sebastidae species (e.g., *Sebastiscus* spp.) were collected as well. Primer-binding sites were slightly shifted among conserved regions only within genus *Sebastes*, and we visually confirmed that hypervariable regions were flanked by the binding sites. The designed primer set was analyzed using IDT OligoAnalyzer^TM^ Tool (https://www.idtdna.com/pages/tools/oligoanalyzer) to ensure optimal *T*_m_ and GC% and mitigate possible dimer formations (Table 1).

**TABLE 1.**
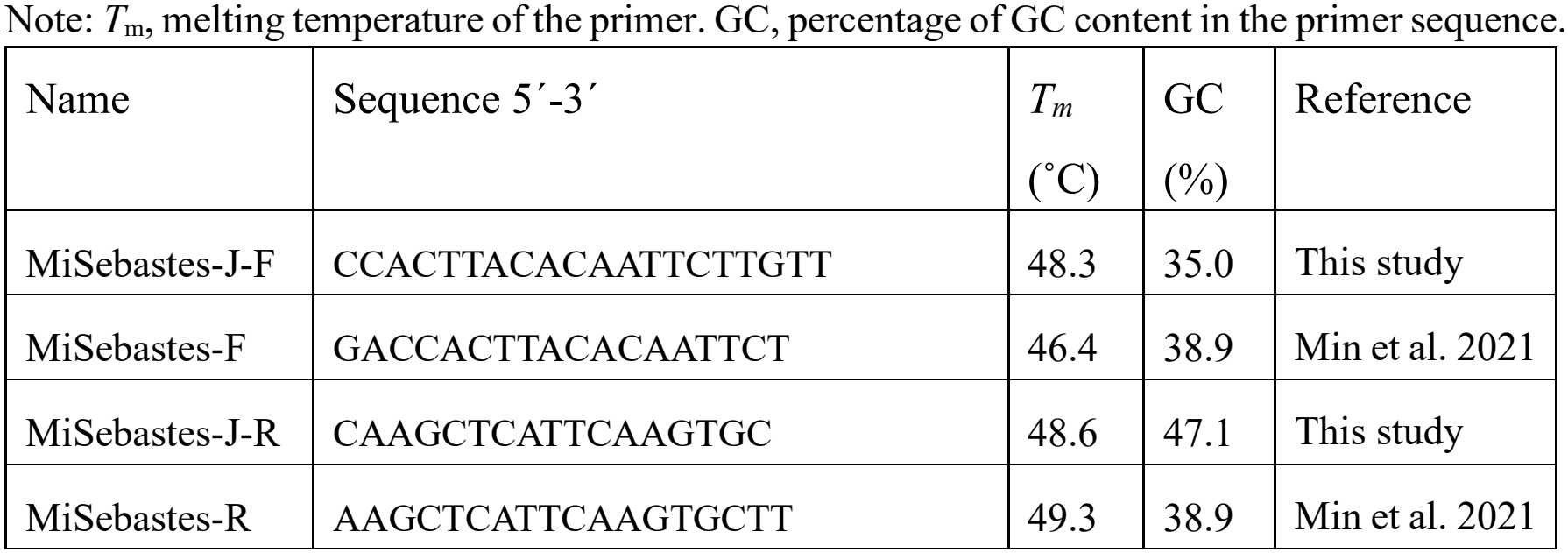
The designed PCR primers used for amplifying 188 bp of the mitochondrial DNA cytochrome *b* (cyt *b*) gene region of genus *Sebastes*. For library preparation, the Illumina adapter tails were appended to the 5’ ends of these primers. Note: *T*_m_, melting temperature of the primer. GC, percentage of GC content in the primer sequence.

### 2.3. Library preparation and sequencing

First-round PCR was performed on all 49 samples with MiFish-U (Miya et al., 2015) and with MiSebastes-J; the original MiSebastes primers were additionally applied to 16 samples for primer comparison (Appendix S2). Each 10-µL reaction contained 1 × KAPA HiFi HotStart ReadyMix (KAPA Biosystems, Wilmington, MA, USA), 0.3 μM each of the forward and reverse primers (MiFish-U, MiSebastes-J or MiSebastes) and 2.0 μL of extracted DNA. For MiFish, 20 copies of an artificial internal standard were added to each reaction, including the field, extraction and PCR blanks, to apply a concentration-based screening criterion (Table S2.1; Appendix S2). No internal standard was added to the *Sebastes* libraries, because the reads allocated to the standard would have reduced those available for *Sebastes* species detected at low abundance. The thermal profile was 95°C for 3 min; 25 (MiFish) or 35 (MiSebastes-J) cycles of 98°C for 20 s, 65°C (MiFish) or 56°C (MiSebastes-J) for 15 s and 72°C for 15 s; and 72°C for 5 min. Four PCR replicates per sample were pooled to mitigate PCR dropouts, and field, extraction and PCR blanks were processed alongside the samples. Each of the pooled first-PCR products was purified in the elution volume of 17 μL using a GeneRead Size Selection kit (QIAGEN).

Libraries were prepared by a second-round PCR with 8-bp unique dual indices (Table S2.2), allowing reads with mismatched index combinations to be removed (MacConaill et al., 2018), and sequenced on an iSeq 100 platform (2 × 150 bp; Illumina); details are provided in Appendix S2.

### 2.4. Bioinformatic processing

For sequence reads from the MiFish metabarcoding, demultiplexed reads were pre-processed and analyzed using a pipeline PMiFish ver. 2.4 (https://github.com/rogotoh/PMiFish.git), which uses USEARCH v11.0.667 (Edgar, 2010), with parameters as in Kanbe et al. (2023). After the denoising of dereplicated sequence reads, amplicon sequence variants (ASVs) were subjected to taxonomic assignments with an identity ≥98.5% with the reference sequence database (MiFish DB ver. 38) using the “usearch_global” command. ASVs were queried against NCBI nucleotide database using BLASTn, and ASVs assigned to the same species or genus were merged by summing their read counts to form operational taxonomic units (OTUs) at the species or genus level.

Sequence reads from the MiSebastes-J were processed with the same procedures, except that taxonomic assignment was performed against a custom reference database. The database comprised cyt *b* sequences encompassing the MiSebastes-J target region of 40 *Sebastes* species, including 30 species occurring around Japan and the northwestern Pacific and 10 representative species from the northeastern Pacific, together with 29 non-target species of closely related scorpaeniform families (Sebastidae, Scorpaenidae, Hexagrammidae, Cottidae, Agonidae, Liparidae, Triglidae and Platycephalidae), most of which were also detected by MiFish metabarcoding in the study area. The sequences for the custom reference database were retrieved from GenBank (last accessed in February 2022).

### 2.5. Data analyses

#### 2.5.1. OTU screening

OTUs were screened by (1) removing OTUs whose representative sequences showed < 98.5% identity to the top BLASTn hit in the NCBI nucleotide database; (2) merging OTUs assigned to the same taxon, treating congeneric or confamilial species indistinguishable at 100% identity as a single taxon; (3) removing freshwater species and species not recorded around Japan, according to the geographic information in FishBase (ver. 02/2023, https://www.fishbase.se/search.php) and related papers; and (4) removing detections with fewer than 10 reads in a sample (e.g., Nakagawa et al. 2018; Macé et al. 2022). Criteria (1)–(4) were applied to both MiFish and MiSebastes-J datasets. An additional concentration-based criterion was applied to the MiFish dataset (Appendix S2).

#### 2.5.2. Analyses of assemblage composition

Dissimilarity-based analyses of assemblage composition were performed for two assemblages using data from the 43 sites at which MiSebastes-J detected *Sebastes* eDNA: *Sebastes* assemblages based on MiSebastes-J (14 OTUs), and total fish assemblages based on MiFish-U excluding *Sebastes* OTUs (182 OTUs after screening). Read counts were converted to relative abundances within each site and square-root transformed (Hellinger transformation) prior to computing Bray–Curtis dissimilarities. All analyses were repeated on presence/absence data using Jaccard dissimilarity to assess the robustness of each result to the choice of dissimilarity index. All permutation tests used 9,999 permutations, and community analyses were performed with the R package *vegan* ver. 2.7-1 (Oksanen et al., 2025).

Four spatial representations were treated in the community analyses: latitude, Tsugaru, region-2, and region-5. Latitude was included as a continuous variable. The Tsugaru scheme classified sites into groups north and south of the Tsugaru Strait. Because the biogeographic boundary associated with the strait occurs at different latitudes on the Sea of Japan and Pacific coasts, this classification was applied separately to each coast, using 41.311°N on the Sea of Japan coast (between sites 22 and 23) and 41.632°N on the Pacific coast (between sites 13 and 35); all Sea of Okhotsk sites were assigned to the northern group. The region-2 scheme classified sites according to the dominant current system into a Tsushima Warm Current group (OK, NJ and SJ; n = 27) and an Oyashio Current group (NP and SP; n = 16), with Sea of Okhotsk sites assigned to the Tsushima group because the Soya Warm Current is a branch of the Tsushima Current entering the Sea of Okhotsk. The region-5 scheme classified sites into the five sea regions shown in Figure 1. The four spatial representations were compared using distance-based redundancy analysis (dbRDA), and model performance was evaluated using Ezekiel-adjusted *R*² (Peres-Neto et al., 2006). To assess whether the five-region classification captured structure beyond the Tsugaru partition and the current-system classification, we used partial dbRDA with region-5 as the explanatory factor and the Tsugaru partition and region-2 as conditioning variables.

Compositional differences among *Sebastes* assemblages (MiSebastes-J) and total fish assemblages (MiFish-U) were visualized by non-metric multidimensional scaling (NMDS) based on Bray–Curtis dissimilarity index using the R package *vegan* (*k* = 2, trymax = 200). To illustrate the contribution of the Tsugaru Strait division to the ordination, the north–south division was fitted onto the NMDS ordination as a factor using the “envfit” function. Multivariate homogeneity of dispersion between the northern and southern groups was tested using the “betadisper” function. To identify indicator species for each side of the strait, we performed indicator species analysis using the R package *indicspecies* (Cáceres & Legendre, 2009). The strength of association between each species and a group of sites was quantified with the group-equalized point-biserial correlation coefficient (*r*_g_), based on presence/absence data. The resulting permutational *p*-values were adjusted across *Sebastes* OTUs with the Benjamini–Hochberg procedure to control the false discovery rate (Benjamini & Hochberg, 1995; see Table S3.1 in Appendix S3).

#### 2.5.3. Breakpoint analysis

To identify the strongest discontinuity in assemblage composition, we evaluated every possible latitudinal division of each coastal transect using permutational multivariate analysis of variance (PERMANOVA; Anderson, 2001). Sites were ordered by latitude, and each candidate breakpoint between adjacent sites was used to partition the entire transect for each Sea of Japan and Pacific coastline into northern and southern groups. The PERMANOVA pseudo-*F* statistic was then calculated for each partition, and the breakpoint yielding the highest pseudo-*F* was taken as the location of the strongest discontinuity (see Table S3.2 in Appendix S3). Partitions leaving fewer than four sites in either group were excluded, because such unbalanced partitions have low power and their pseudo-*F* is unduly sensitive to a single site. Sea of Okhotsk sites (OK) were excluded as they do not form a continuous latitudinal transect with either the Sea of Japan or Pacific coast. The analysis was conducted for both dissimilarity indices.

We performed a global permutation test to assess the significance of the strongest discontinuity. Assemblages were randomly permuted among sites along each transect, the full breakpoint scan was repeated for each permutation, and the maximum pseudo-*F* was recorded to build a null distribution against which the observed maximum was compared. Finally, because sites north and south of the strait were sampled in partly different years, we tested the Tsugaru partition using only the 21 sites sampled in 2021 (8 northern and 13 southern sites; see Table S3.3).

#### 2.5.4. Relationships between OTU richness and environmental variables

To examine local environmental correlates of OTU richness detected by MiSebastes-J and MiFish, we obtained three site-level variables. Mean depth (m) was calculated by averaging the isobath data from the M7000-series Sea Bottom Topography Digital Data (Japan Hydrographic Association) within a 500-m-radius buffer around each sampling site. Seagrass bed area (km²) within the same buffer was obtained from the GIS database of the Ministry of the Environment, Japan (https://gis.biodic.go.jp/). These spatial analyses were performed in ArcGIS Pro 2.4.0. Seascape type at each sampling point was classified as rocky shore or artificial structure (e.g., seawalls).

Relationships between OTU richness and these local variables were analyzed using generalized linear models (GLMs), with sea region (five levels) included as a fixed effect to account for regional differences. The overall effect of sea region was assessed by a likelihood-ratio test. Six sites with missing values for the GIS-derived variables were excluded, leaving 43 sites. These sites included those at which *Sebastes* was not detected and thus differed from the sites used in the analyses of assemblage composition. Overdispersion was assessed by the dispersion ratio of a Poisson GLM (Pearson χ²/residual degrees of freedom); a ratio substantially greater than 1.00 was taken to indicate overdispersion (Zuur et al., 2009). *Sebastes* OTU richness showed no overdispersion (dispersion ratio = 0.94) and was modeled with a Poisson distribution, whereas total fish OTU richness was overdispersed (dispersion ratio = 1.55) and was modeled with a negative binomial distribution. Negative binomial GLMs were fitted with the R package *MASS* (Venables & Ripley, 2002), and predicted values were obtained with the R package *ggeffects* (Lüdecke, 2018). All analyses were conducted in R version 4.4.1 (R Core Team, 2024).

### 2.6. Use of artificial intelligence (AI) tools

Generative AI tools, Claude (Anthropic) and ChatGPT (OpenAI), were used to assist with two aspects of this study: (1) developing and revising R code for the statistical analyses described above, including suggestions on analytical options; and (2) revising English text in all sections of the manuscript, including translation from Japanese. All analytical choices, code outputs and text were checked and revised by the authors. The authors take full responsibility for the content of the manuscript.

## 3. Results

### 3.1. eDNA detection

MiFish metabarcoding yielded 267 fish OTUs, of which 192 remained after screening. Given the limited species-level resolution of MiFish, the four OTUs assigned to *Sebastes* were merged into a single genus-level OTU, which was detected at 44 of the 49 sites. The MiSebastes-J assay resolved 14 *Sebastes* OTUs: 11 were assigned to individual species, including two provisional assignments (*S. hubbsi* and *S. itinus*), and three to species complexes (the *S. inermis*, *S. pachycephalus* and *S. vulpes* complexes; see Supplementary Result 2 in Appendix S2 for more details). MiSebastes-J detected *Sebastes* eDNA at 43 of the 49 sites, with 1–7 OTUs per site. Both assays detected *Sebastes* eDNA at 42 sites. MiFish alone detected the genus at two sites (sites 47 and 48), whereas MiSebastes-J alone detected it at one site (site 38).

To ensure comparability, subsequent analyses of both assemblages were restricted to the 43 sites where MiSebastes-J detected *Sebastes* eDNA. No target-fish sequences were detected in the negative controls for either assay; only internal standard sequences were recovered from the MiFish negative controls.

The geographic distributions of *Sebastes* OTUs differed across the Tsugaru Strait (Figure 2). North of the strait, the OTUs corresponding to *S. taczanowskii* and *S. schlegelii* were detected most frequently, and seven OTUs were detected exclusively at northern sites (*S. trivittatus, S. vulpes* complex*, S. steindachneri, S. glaucus, S. minor, S. itinus* and *S. owstoni*). South of the strait, the *S. pachycephalus* complex was detected at 19 of 21 sites, frequently together with the *S. inermis* complex.

**FIGURE 2.**
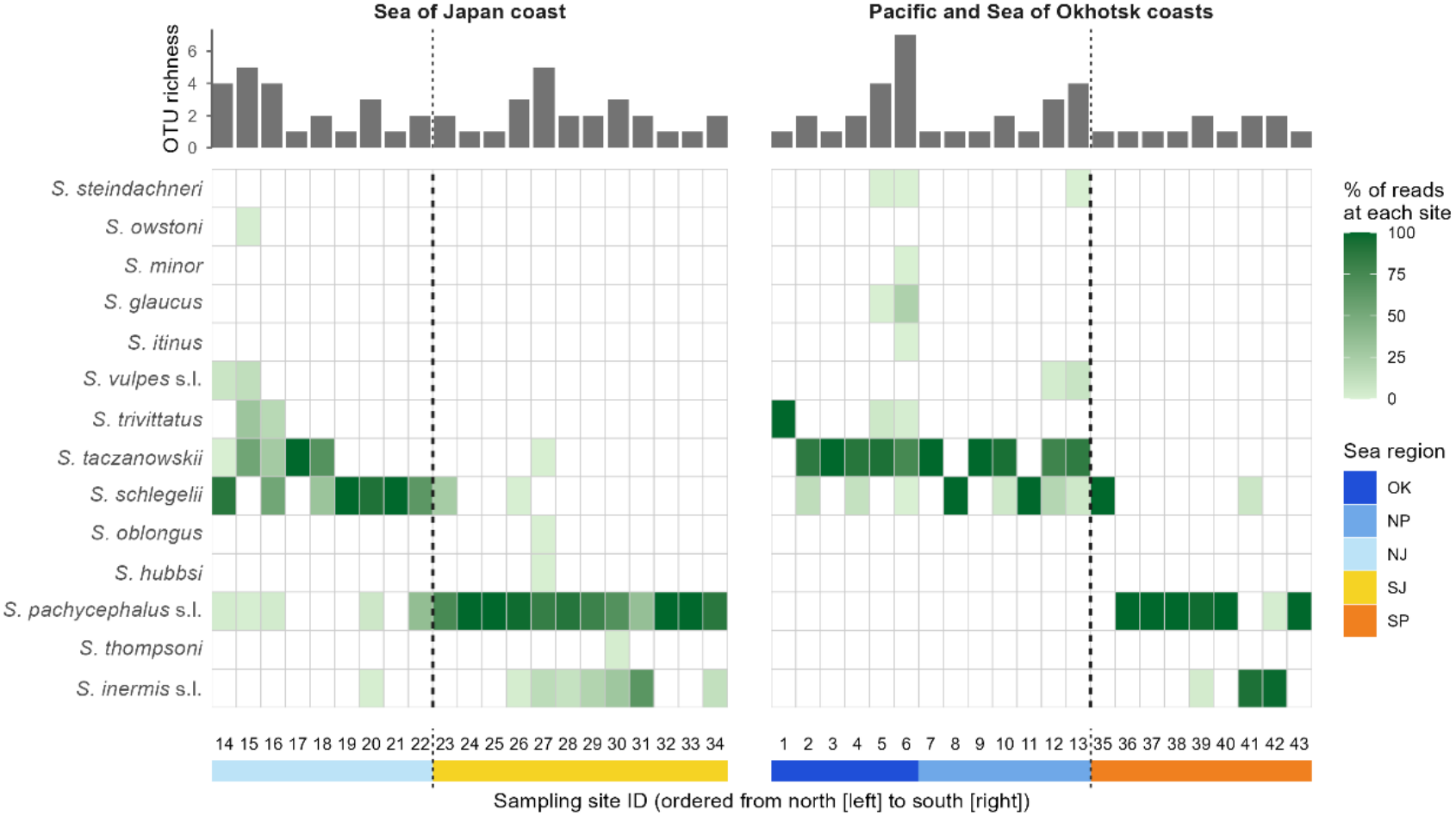
Detection patterns of *Sebastes* OTUs using MiSebastes-J metabarcoding at each site on the Sea of Japan coast (left) and the Pacific and Sea of Okhotsk coasts (right). Color intensity indicates relative read abundance of each OTU at each site. Bars at the top show OTU richness at each site, and the color bands at the bottom indicate sea regions (Figure 1). Vertical dashed lines indicate the position of the Tsugaru Strait.

### 3.2. Geographic structuring of assemblage composition

Based on Bray–Curtis dissimilarities, the Tsugaru partition explained more compositional variation than latitude for both *Sebastes* (adjusted *R*² = 0.332 vs. 0.274) and the total fish assemblage (adjusted *R*² = 0.104 vs. 0.091; Table 2). The Tsugaru partition explained approximately 3.2 times as much compositional variation in Sebastes as in the total fish assemblage, based on adjusted *R*² values. The current-system classification was not significantly associated with *Sebastes* assemblage composition (adjusted *R*² = −0.014, *p* = 0.868) but explained a small but significant proportion of the variation in the total fish assemblage (adjusted *R*² = 0.019, *p* = 0.010). Analyses using Jaccard dissimilarities yielded consistent results for the current-system classification (*Sebastes*: adjusted *R*² = −0.009, *p* = 0.718; total fish assemblage: adjusted *R*² = 0.014, *p* = 0.017; Table 2).

**TABLE 2.** Comparison of spatial representations for *Sebastes* assemblages (MiSebastes-J) and total fish assemblages excluding *Sebastes* (MiFish-U), based on distance-based redundancy analysis (dbRDA, *n* = 43, 9,999 permutations). Tsugaru divides sites north and south of the Tsugaru Strait. Region-2 divides sites by current system (Tsushima Warm Current group: OK, NJ, SJ; Oyashio group: NP, SP). Region-5 corresponds to the five sea divisions in Figure 1.

| **Assemblage** | **Spatial representation** | ***df*** | **Adjusted *R*<sup>2</sup> (Bray–Curtis)** | ***p*-value** | **Adjusted *R*<sup>2</sup> (Jaccard)** | ***p*-value** |
|---|---|---|---|---|---|---|
| ***Sebastes* assemblage (MiSebastes-J)** | Latitude<br>(continuous) | 1 | 0.274 | <0.001*** | 0.192 | <0.001*** |
|  | Tsugaru | 1 | 0.332 | <0.001*** | 0.215 | <0.001*** |
|  | Region-2<br>(current system) | 1 | −0.014 | 0.868 | −0.009 | 0.718 |
|  | Region-5<br>(sea divisions) | 4 | 0.379 | <0.001*** | 0.223 | <0.001*** |
| **Total fish assemblage (MiFish-U)** | Latitude<br>(continuous) | 1 | 0.091 | <0.001*** | 0.081 | <0.001*** |
|  | Tsugaru | 1 | 0.104 | <0.001*** | 0.093 | <0.001*** |
|  | Region-2<br>(current system) | 1 | 0.019 | 0.010* | 0.014 | 0.017* |
|  | Region-5<br>(sea divisions) | 4 | 0.191 | <0.001*** | 0.163 | <0.001*** |

The five-region classification explained slightly more variation than the Tsugaru partition (adjusted *R*² = 0.379 for *Sebastes* and 0.191 for the total fish assemblage), but its additional explanatory contribution after accounting for the Tsugaru and current-system classifications was limited (partial adjusted *R*² = 0.046, *p* = 0.010 for *Sebastes*; 0.061, *p* < 0.001 for the total fish assemblage). When Jaccard dissimilarities were used, this additional contribution was not significant for *Sebastes* (partial adjusted *R*² = 0.008, *p* = 0.250) but remained significant for the total fish assemblage (partial adjusted *R*² = 0.049, *p* < 0.001).

NMDS ordinations showed separation between northern and southern sites, primarily along the first ordination axis (stress = 0.064 for *Sebastes* and 0.167 for the total fish assemblage; Figure 3). The Tsugaru partition was significantly associated with the NMDS configurations for both assemblages, with a higher ordination-fit *R*² for *Sebastes* (envfit, *R²* = 0.575, *p* < 0.001) than for the total fish assemblage (*R²* = 0.476, *p* < 0.001). The difference in within-group multivariate dispersion between northern and southern sites was not statistically significant for *Sebastes* (betadisper, *F* = 3.85, *p* = 0.052) but was significant for the total fish assemblage (*F* = 12.67, *p* < 0.001). Thus, differences in multivariate dispersion may have contributed to the observed north–south differentiation in the total fish assemblage. The northern and southern 95% dispersion ellipses overlapped slightly for *Sebastes*. Several sites on both sides of the strait had only one detected OTU, corresponding to *S. schlegelii* (sites 8, 11, 19 and 21 to the north and site 35 to the south), contributing to this overlap.

**FIGURE 3.**
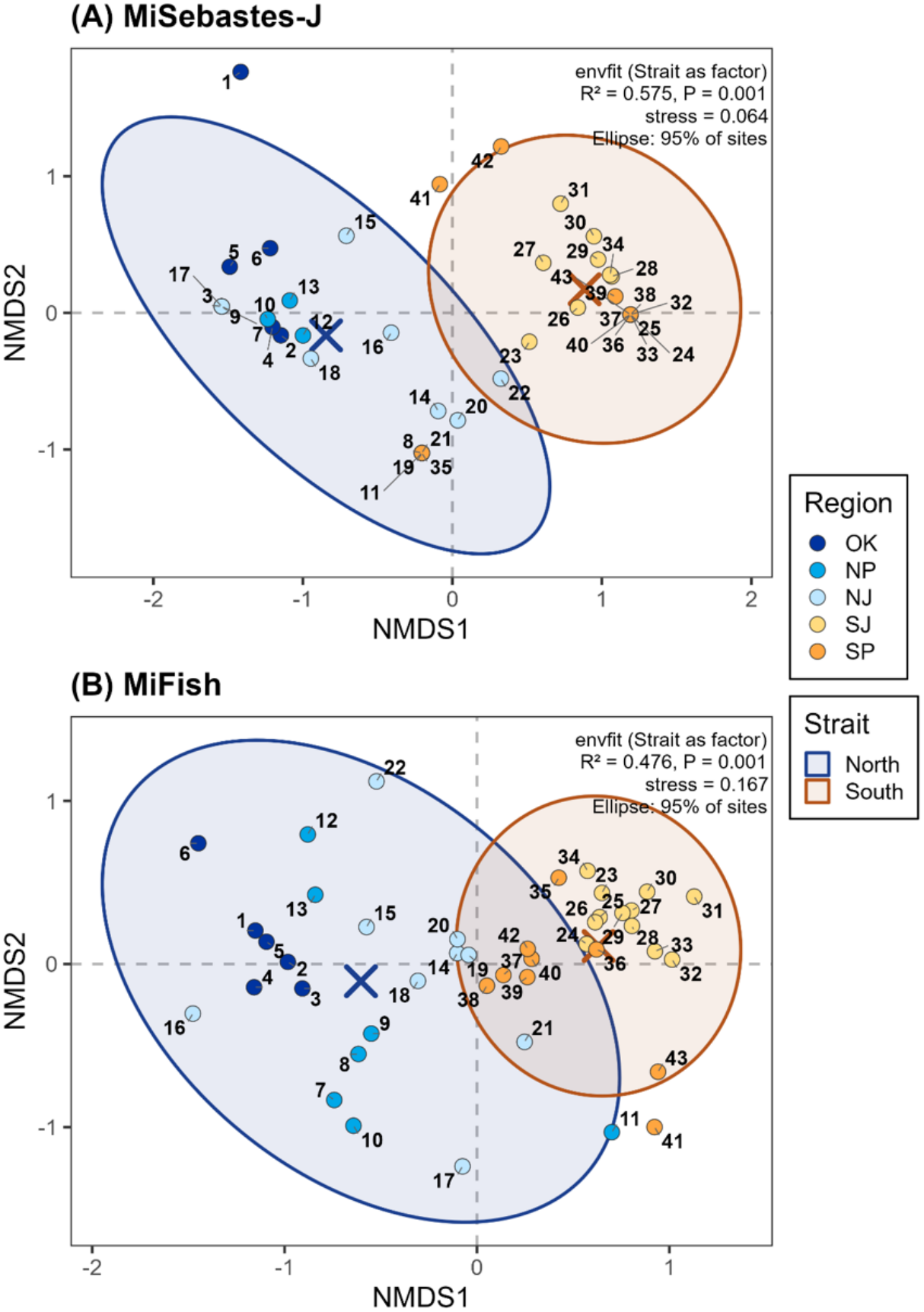
Non-metric multidimensional scaling (NMDS) ordinations of (A) the *Sebastes* assemblage (MiSebastes-J; 14 OTUs) and (B) the total fish assemblage (MiFish; 182 OTUs) at 43 sites. Ordinations are based on Bray–Curtis dissimilarities calculated from Hellinger-transformed read counts. Numbers indicate site IDs (Figure 1; Appendix S1), and symbol colors indicate the five regions. Cross symbols show the centroids of the northern (blue) and southern (orange-brown) groups separated by the Tsugaru Strait, and ellipses represent 95% dispersion regions for each group, assuming a bivariate normal distribution.

Four *Sebastes* OTUs were significantly associated with one side of the strait after Benjamini–Hochberg correction (adjusted *p* < 0.05 in all four cases; Table S3.1). *S. taczanowskii* (*r*_g_ = 0.659) and *S. schlegelii* (*r*_g_ = 0.495) were associated with the northern group, whereas the *S. pachycephalus* complex (*r*_g_ = 0.684) and the *S. inermis* complex (*r*_g_ = 0.491) were associated with the southern group. *S. trivittatus* was detected only north of the Tsugaru Strait (5 of 22 northern sites versus 0 of 21 southern sites), but its association was not significant after multiple-testing correction (*r*_g_ = 0.358, unadjusted *p* = 0.048; adjusted *p* = 0.134).

### 3.3. Location of the strongest compositional discontinuity

The breakpoint analysis consistently identified the vicinity of the Tsugaru Strait as the location of the strongest compositional discontinuity (Figure 4, Table S3.2). The observed maximum pseudo-*F* values were significant in global permutation tests that accounted for the selection of the optimal breakpoint among candidate locations (all *p* < 0.001; Table S3.2). Based on Bray–Curtis dissimilarities, the optimal breakpoint was located at the Tsugaru Strait for the total fish assemblage on both coasts and for *Sebastes* on the Sea of Japan coast. For *Sebastes* on the Pacific coast, the optimal breakpoint occurred one sampling interval south of the strait. The greater explanatory power of the Tsugaru partition for *Sebastes* was also evident in the coast-specific analyses. On the Sea of Japan and Pacific coasts, the Tsugaru partition accounted for 1.7 and 1.8 times as much compositional variation in *Sebastes* as in the total fish assemblage, respectively (Bray–Curtis *R*² = 0.600 vs. 0.348 and 0.409 vs. 0.225). The association between the Tsugaru partition and assemblage composition remained significant in an analysis restricted to the 21 sites sampled in 2021 (8 northern and 13 southern sites; *Sebastes*: *R²* = 0.448; total fish: *R²* = 0.303; both *p* < 0.001), suggesting that the observed discontinuity was not solely attributable to differences in sampling year. Analyses based on Jaccard dissimilarities showed broadly consistent patterns (Table S3.3).

**FIGURE 4.**
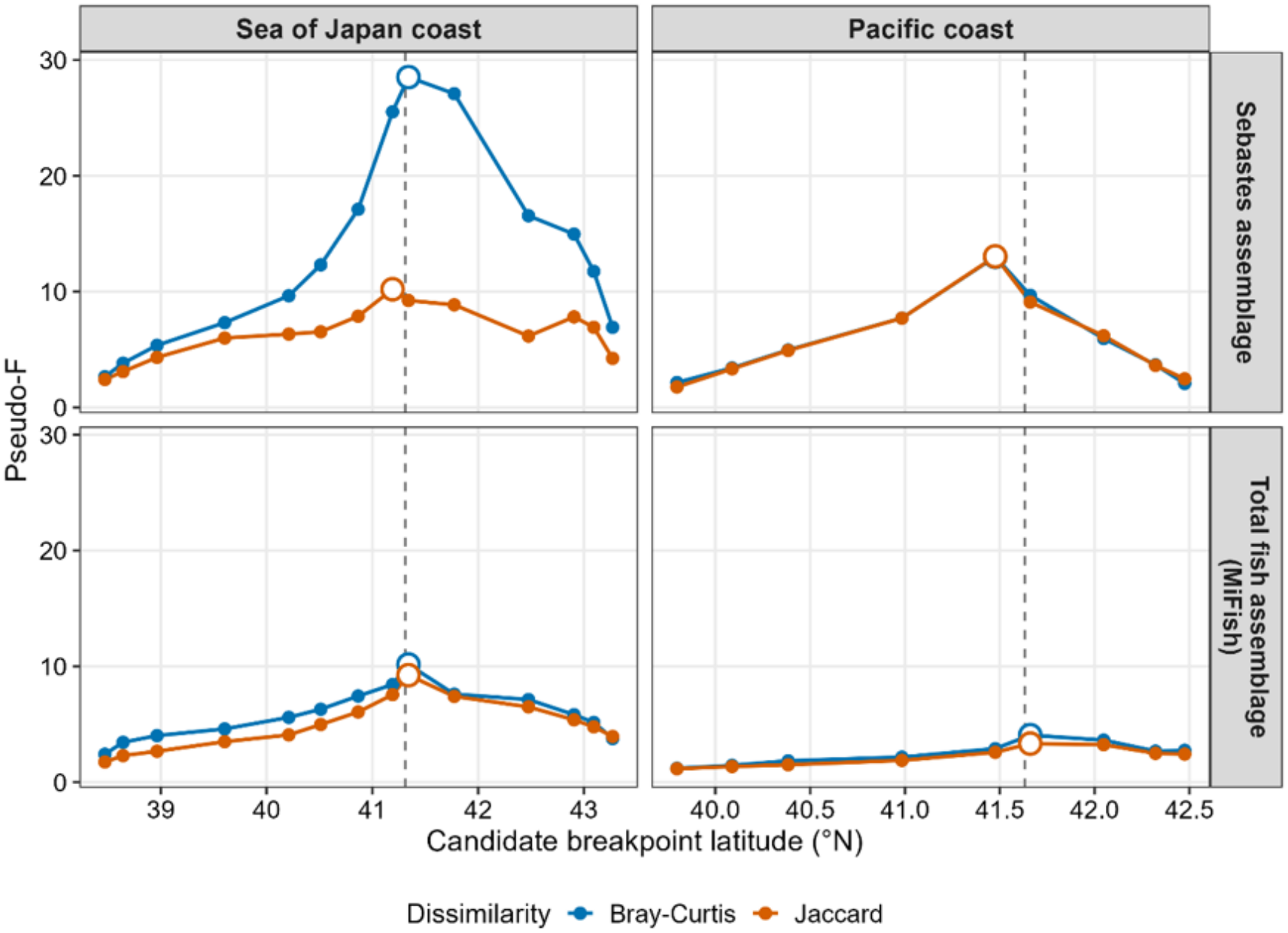
Breakpoint analysis identifying the latitudinal boundary that maximizes the north–south difference in assemblage composition. For each coast, sites were ordered by latitude and successively partitioned into southern and northern groups at every eligible candidate breakpoint between adjacent sites; the strength of the resulting separation was quantified using the pseudo-*F* statistic of a one-way PERMANOVA (Table S3.2). Left and right panels show the Sea of Japan and Pacific coasts, respectively; upper and lower panels show *Sebastes* assemblages (MiSebastes-J) and total fish assemblages (MiFish), respectively. Blue lines represent results based on Bray–Curtis dissimilarities calculated from Hellinger-transformed read counts, and orange lines represent those based on Jaccard dissimilarities. Open circles mark the breakpoint yielding the highest pseudo-*F* for each dissimilarity measure, and vertical dashed lines denote the latitude of the Tsugaru Strait. The observed maximum pseudo-*F* values were significant in global permutation tests accounting for breakpoint selection (9,999 permutations; all p < 0.001).

### 3.4. Relationships between OTU richness and environmental factors

*Sebastes* OTU richness was positively associated with mean water depth surrounding the sampling sites (Poisson GLM, estimate = 0.060, SE = 0.024, *z* = 2.53, *p* = 0.011; Table 3, Figure 5). Expected OTU richness was approximately 6.2% higher for each additional meter of mean depth. Neither seagrass bed area nor seascape type was significantly associated with *Sebastes* OTU richness. In contrast, no significant associations were detected between total fish OTU richness and any of the examined local environmental variables (negative binomial GLM; Table 3). Sea region, included as a fixed effect to account for regional differences, was not significantly associated with OTU richness in either *Sebastes* (likelihood-ratio test, *χ*² = 7.06, *p* = 0.133) or the total fish assemblage (*χ*² = 4.89, *p* = 0.299).

**FIGURE 5.**
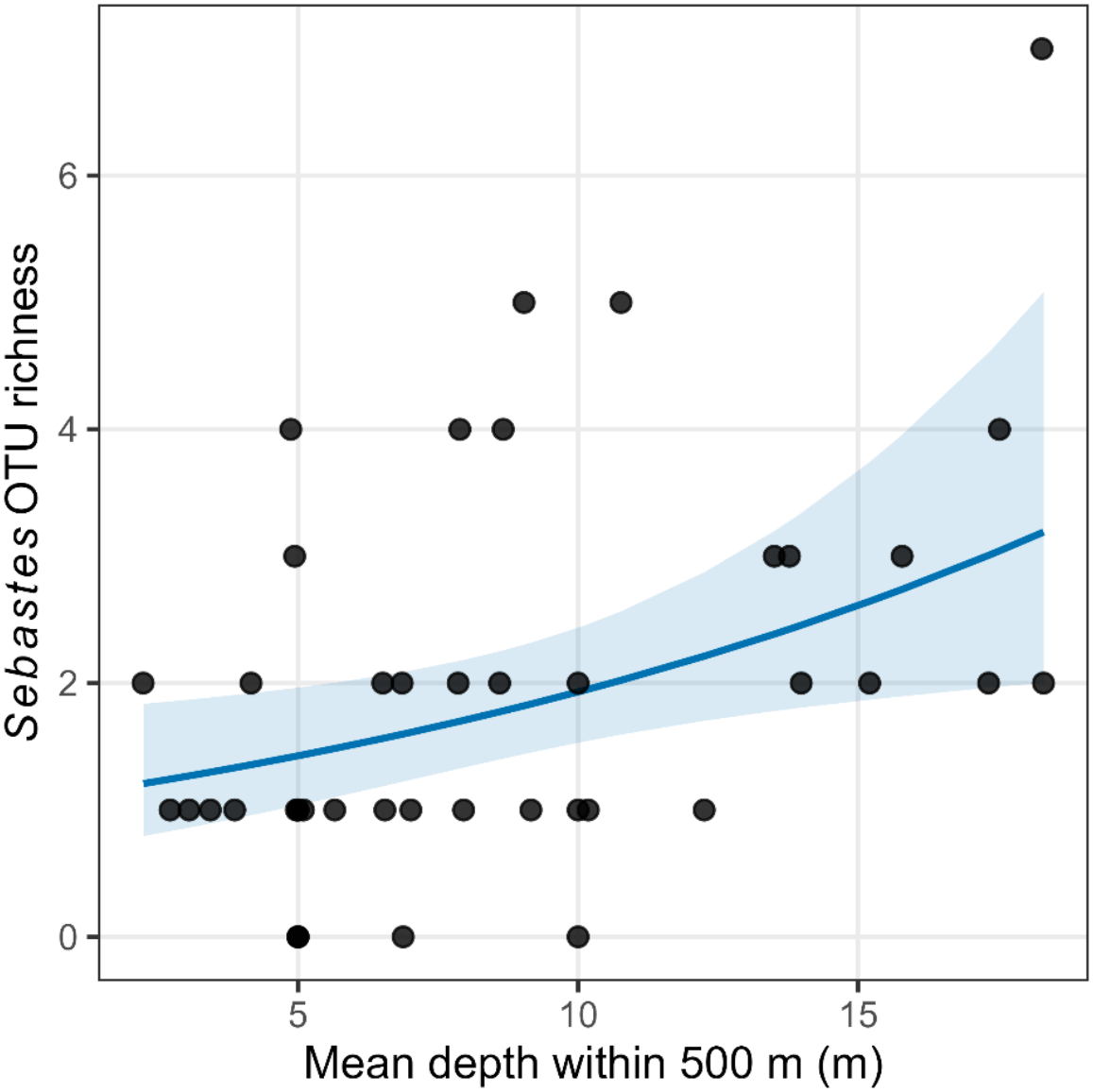
Relationship between *Sebastes* OTU richness and the mean water depth within a 500-m buffer around each sampling site. The line and shaded area show the model-predicted OTU richness and its 95% confidence interval, respetively, based on the Poisson GLM (Table 3). Points show observed OTU richness (*n* = 43 sites).

**TABLE 3.** Generalized linear models relating OTU richness to local environmental variables (*n* = 43). *Sebastes* OTU richness (MiSebastes-J) was modeled with a Poisson distribution and total fish OTU richness (MiFish-U) with a negative binomial distribution because of overdispersion. Sea region (five levels; reference, OK) was included as a fixed effect; its overall effect was not significant for either response (likelihood-ratio test, *df* = 4: *Sebastes*, *χ*² = 7.06, *p* = 0.133; total fish, *χ*² = 4.89, *p* = 0.299). Note: SE, standard errors. Significant codes: \**p* < 0.05, \*\*\**p* < 0.001.

| **Response variable** | **Explanatory variable** | **Estimate** | ***SE*** | ***z*-value** | ***p*-value** |
|---|---|---|---|---|---|
| ***Sebastes***<br>OTU richness | (Intercept) | 0.581 | 0.459 | 1.27 | 0.206 |
|  | **Mean depth (m)** | **0.060** | **0.024** | **2.53** | **0.011\*** |
|  | Seagrass bed area (km<sup>2</sup>) | −0.612 | 1.270 | −0.48 | 0.630 |
|  | Seascape (artificial structure) | −0.140 | 0.262 | −0.54 | 0.592 |
| Total fish<br>OTU richness | (Intercept) | 3.348 | 0.150 | 22.32 | <0.001*** |
|  | Mean depth (m) | 0.007 | 0.008 | 0.90 | 0.366 |
|  | Seagrass bed area (km<sup>2</sup>) | 0.167 | 0.372 | 0.45 | 0.653 |
|  | Seascape (artificial structure) | −0.061 | 0.084 | −0.72 | 0.469 |

## 4. Discussion

Assemblages of closely related rockfishes along the northern Japanese coast exhibited distinct spatial patterns at regional and local scales. At the regional scale, *Sebastes* assemblage composition was characterized by a pronounced discontinuity near the Tsugaru Strait, with little evidence of spatial differentiation associated with the major ocean-current systems. At the local scale, *Sebastes* OTU richness was positively associated with the mean water depth surrounding sampling sites. The total fish assemblage also showed compositional differentiation across the strait, but the Tsugaru partition explained a substantially smaller proportion of its variation. Its composition was additionally associated with the ocean-current classification and finer regional subdivisions, whereas its richness showed no significant association with depth.

### 4.1. Contrasting spatial structure of *Sebastes* and the total fish assemblage

Compositional turnover in *Sebastes* assemblages was better explained by the Tsugaru partition than by a continuous latitudinal gradient (Table 2, Figure 4). At the genus-specific taxonomic resolution, this discontinuity was characterized by turnover in frequently detected taxa across the strait, with *S. taczanowskii* and *S. schlegelii* associated with northern assemblages, and the *S. pachycephalus* complex and the *S. inermis* complex with southern assemblages (Table S3.1). The geographic position of this marine assemblage boundary approximately coincides with Blakiston’s Line, which was originally described as a distributional boundary for terrestrial organisms (Blakiston, 1883).

The Tsugaru Strait also marked a compositional discontinuity in the total fish assemblage, indicating that the observed biogeographic division extends beyond *Sebastes*. However, the Tsugaru partition explained 3.2 times as much compositional variation in *Sebastes* as in the total fish assemblage, based on adjusted *R*² values, with the same tendency observed in the coast-specific analyses. This finding suggests that the strength of biogeographic boundaries can depend on taxonomic scope. Conversely, the current-system classification explained significant variation only in the total fish assemblage, which may reflect taxa whose distributions are associated with the water masses of the Tsushima Warm Current and Oyashio Current systems. Analyzing *Sebastes* separately from the broader assemblage thus revealed a more pronounced compositional discontinuity and highlighted the contribution of congeneric taxon turnover to regional biogeographic structure.

### 4.2. Processes underlying the pronounced boundary in *Sebastes*

The pronounced discontinuity in *Sebastes* contrasts with the characterization of the strait as a zone of faunal mixing for shallow-water marine fishes (Kai, Motomura & Matsuura, 2022). Despite the apparent continuity of marine environments, historical processes or limitations on dispersal or establishment may have contributed to this discontinuity. With respect to historical processes, Pleistocene sea-level fluctuations have been implicated in the allopatric divergence of rockfish lineages in the NWP (Muto & Kai, 2023). The present-day compositional discontinuity may therefore partly reflect historical isolation and subsequent range expansion rather than contemporary restrictions on dispersal alone. Integrating phylogeographic information with contemporary assemblage data would help clarify the relative contributions of historical and ongoing ecological processes.

The movement patterns of coastal rockfishes have been investigated along both the northeastern and northwestern Pacific coasts, with many species exhibiting strong site fidelity. Telemetry and tagging studies have shown that adults typically maintain restricted home ranges and, even when seasonal horizontal or vertical movements occur, often return to their original territories (Mitamura et al., 2009; Zhang et al., 2015; Kuroda et al., 2021). *Sebastes* species are also viviparous and release larvae rather than pelagic eggs (Wourms, 1991). Consequently, long-distance dispersal is likely to depend primarily on larval and early juvenile stages, and juveniles of some *Sebastes* species have been reported to associate with drifting seaweed (Kokita & Omori, 1999). However, these life-history characteristics alone do not establish whether dispersal across the Tsugaru Strait is limited. Even if larvae and juveniles cross the strait, differences in environmental suitability or post-settlement survival could restrict the establishment of populations beyond their current distributions.

Biotic interactions, including competition among congeners, represent another possible mechanism contributing to the observed distributional patterns. Stable isotope analysis of a species-rich rockfish assemblage in Southeast Alaska suggested that trophic niche partitioning may contribute to coexistence among congeners (Suchomel & Belk, 2022). Conversely, strong niche overlap could limit coexistence where ecologically similar species come into contact. For example, *S. taczanowskii* and members of the *S. inermis* complex are both water-column-associated rockfishes with similar morphologies, yet the former was detected mainly north of the strait and the latter mainly south of it. If competition contributes to this pattern, congeners that replace one another across the strait may exhibit greater ecological niche overlap than those co-occurring at the same sites. Testing this hypothesis would require information on niche overlap, species interactions, and the establishment success of dispersing individuals. Surveys of juvenile recruitment on both sides of the strait, combined with assessments of larval transport and post-settlement survival, could help distinguish dispersal limitation from barriers to establishment.

### 4.3. Depth-associated diversity at local scales

At the local scale, expected *Sebastes* OTU richness increased by approximately 6.2% per meter of mean depth, according to the fitted model. No such association was detected for total fish OTU richness, suggesting that the relationship between depth and observed richness may differ between *Sebastes* and the broader fish assemblage.

For demersal fishes, water depth is associated with multiple environmental gradients, including changes in light availability, substrate composition, and prey communities, which may provide opportunities for habitat segregation (Behrens et al., 2021; Prada & Hellberg, 2021). Depth-related segregation over distances exceeding 100 m in depth has been shown to be associated with cryptic diversification within the vermilion rockfish (*S. miniatus*) in the northeast Pacific (Hyde et al., 2008). The present results suggest that variation in surrounding water depth is also associated with local *Sebastes* richness in the shallower nearshore environments examined here. Together, the regional compositional discontinuity and the local depth–richness relationship suggest that the spatial organization of *Sebastes* assemblages may involve processes operating at different geographic and environmental scales. Regional differences in species composition may define the available species pool, whereas local habitat characteristics may influence the number of congeners present near, or detected at, individual sampling sites.

The association between depth and *Sebastes* richness has several possible explanations. Deeper surrounding waters may support a greater number of congeners by providing a wider range of habitats, or eDNA released by species inhabiting deeper waters may be transported to the nearshore sampling sites. These mechanisms are not mutually exclusive, and the absence of a significant depth–richness relationship in the broader fish assemblage does not rule out an influence of eDNA transport. Clarifying the basis of the relationship between depth and the number of detected taxa will require vessel-based surveys with water sampling from multiple depth layers, which would allow depth-associated patterns of species distribution to be characterized in greater detail. Combined with high-resolution seafloor topographic data, such depth-stratified surveys would also permit evaluation of whether congeners segregate along the depth gradient, and hence whether vertical niche partitioning may contribute to their local coexistence.

### 4.4. Performance and remaining limitations of the *Sebastes*-specific detection system

MiSebastes-J provided substantially greater taxonomic resolution within *Sebastes* than MiFish and detected more *Sebastes* OTUs than either MiFish or the original MiSebastes assay (Appendix S2, Table S2.3). The assay also showed high specificity for the target genus when tested against the non-target taxa included in the evaluation. The detected OTUs represented species with contrasting ecological characteristics. The *S. inermis* complex and *S. taczanowskii*, which exhibit water-column-associated behavior, were frequently detected alongside the *S. pachycephalus* complex, which is more closely associated with benthic habitats. This suggests that nearshore eDNA sampling can detect rockfishes with different habitat associations, although detection does not necessarily indicate their presence at the precise sampling location. The limited detection of offshore-associated species such as *S. thompsoni* may partly reflect the nearshore sampling design.

A remaining limitation concerns species-level identification within closely related lineages. Three OTUs represented the *S. inermis*, *S. pachycephalus* and *S. vulpes* complexes, whose members have undergone recent taxonomic reassessment and may exhibit hybridization or incomplete separation of mitochondrial lineages (Kai et al., 2011; Muto et al., 2019; Deville et al., 2023), and two were assigned to species provisionally on the basis of known geographic distributions (Supplementary Result-2). Incomplete reference databases and limited differentiation among mitochondrial sequences constrain species-level identification. More comprehensive reference libraries and, where necessary, nuclear markers may improve taxonomic resolution. Because each unresolved species complex was treated as a single unit, any compositional turnover among its members would not have been detected, potentially obscuring additional biogeographic differentiation within *Sebastes.* The degree of range overlap or parapatry among such closely related species remains poorly understood, and resolving their distributions would advance understanding of ecological isolation mechanisms in the sea.

Another consideration is that the comparison between *Sebastes* and the total fish assemblage was based on different metabarcoding assays. Although both assemblages were analyzed using the same set of sampling sites, differences in marker-specific detection efficiency and taxonomic resolution may have influenced the observed spatial patterns. The contrasting patterns therefore cannot be attributed solely to differences in taxonomic scope. Nevertheless, the comparison demonstrates the value of complementing fish-universal metabarcoding with genus-specific assays to uncover biogeographic patterns that might otherwise remain obscured.

Overall, this study demonstrates that genus-specific eDNA metabarcoding can reveal pronounced biogeographic differentiation among closely related marine fishes and identify taxon turnover that may be obscured in broader community surveys. The contrasting spatial patterns of *Sebastes* and the total fish assemblage suggest that both the strength of biogeographic boundaries and their environmental correlates can depend on taxonomic scope. The geographic discontinuity near the Tsugaru Strait, together with the association between local *Sebastes* richness and surrounding water depth, highlights the importance of examining assemblage structure at multiple spatial and taxonomic scales. Such approaches can improve our understanding of how regional species pools and local environmental conditions contribute to the spatial organization of closely related marine species.

## Data Accessibility Statement

Raw sequence reads are available in the DDBJ Sequence Read Archive under BioProject PRJDBxxxxx (MiFish-U: DRRxxxxxx–DRRxxxxxx; MiSebastes-J: DRRxxxxxx–DRRxxxxxx). Site information, OTU tables of read counts (and eDNA concentrations for MiFish), the custom reference database used for MiSebastes-J, and the R scripts used for the statistical analyses will be made available from Dryad upon publication. Additional methods and results are provided in the Supporting Information.

## Supporting Information

Appendix S1 (csv). Information on the 49 eDNA sampling sites (Table S1). This file is not included in the preprint version and will be made available upon publication.

Appendix S2 (docx). Supplementary laboratory methods and results: second-round PCR, library purification and sequencing (Supplementary Method-1); conversion of read counts to eDNA concentrations (Supplementary Method-2); library preparation for comparing the detection performance of MiSebastes-J and the original MiSebastes primer sets (Supplementary Method-3); comparison of detection performance between MiSebastes-J and MiSebastes (Supplementary Result-1); taxonomic assignments of *Sebastes* OTUs (Supplementary Result-2); sequence of the internal standard DNA used for MiFish metabarcoding (Table S2.1); second-PCR primers used for Illumina sequencing (Table S2.2); and OTUs detected by MiSebastes-J and MiSebastes in the primer comparison (Table S2.3).

Appendix S3. Supplementary results of the community analyses; indicator species analysis of the *Sebastes* OTUs (Table S3.1), breakpoint analysis along the Sea of Japan and Pacific coasts (Table S3.2), and robustness of the Tsugaru partition to sampling year (Table S3.3).

