## Appendix S2 for "Contrasting biogeographic patterns of *Sebastes* rockfishes and broader fish assemblages along northern Japan"

**Table of contents**

- Supplementary Method-1: Second-round PCR, library purification and sequencing
- Supplementary Method-2: Conversion of read counts to eDNA concentrations
- Supplementary Method-3: Library preparation for comparing the detection performance of MiSebastes-J and the original MiSebastes primer sets
- Supplementary Result-1: Comparison of detection performance between MiSebastes-J and MiSebastes
- Supplementary Result-2: Taxonomic assignments of *Sebastes* OTUs
- Table S2.1: Sequence of the internal standard DNA used for MiFish metabarcoding
- Table S2.2: Second-PCR primers used for Illumina sequencing
- Table S2.3: OTUs detected by MiSebastes-J and MiSebastes in the primer comparison

**Supplementary Method-1: Second-round PCR, library purification and sequencing**

Second-round PCR was performed with Illumina adaptors and 8-bp unique dual indices (Table S2.2), allowing reads with mismatched index combinations caused by index hopping to be removed (MacConaill et al., 2018). Each 15-µL reaction contained 7.5 µL of 2× KAPA HiFi HotStart ReadyMix, 0.45 µL of each 10-µM primer and 1.0 µL of purified first-round PCR product, and was run at 95°C for 3 min; 18 cycles of 98°C for 20 s and 72°C for 15 s; and 72°C for 5 min. The products were pooled and purified with a QIAquick PCR Purification Kit (QIAGEN; 40-µL elution). Target-sized bands (366 bp for MiFish and 336 bp for MiSebastes-J) were excised after electrophoresis on E-Gel EX 2% agarose gels (Thermo Fisher Scientific) and purified with FastGene Gel/PCR Extraction (NIPPON Genetics, Tokyo, Japan). The DNA concentration of the library was measured with a Qubit dsDNA HS assay kit on a Qubit 3.0 fluorometer (Thermo Fisher Scientific) and adjusted to 1.0 nM. To improve sequencing quality, the libraries were combined with libraries from other amplicon sequencing projects and sequenced with 2 × 150 bp paired-end reads and a PhiX Control library v3 on the iSeq 100 platform using the iSeq v2 Reagent Kit (Illumina, San Diego, CA, USA).

**Supplementary Method-2: Conversion of read counts to eDNA concentrations**

For the MiFish libraries, read counts of the internal standard (20 copies per PCR tube) were used to convert the read counts of each OTU to eDNA concentrations (copies per liter of filtered seawater; copies/L) as follows:

$$eDNA concentration= \frac{reads of the OTU}{reads of the internal standard}\times20 copies \times\frac{elution volume}{template volume}\times\frac{1000}{filtered volume}$$

Because the concentrations were based on a single internal standard without a calibration curve, they were regarded as semi-quantitative. The concentrations were used only for screening. In addition to the criterion of fewer than 10 reads in a sample (Section 2.5.1), detections below 1.0 copies/L of filtered seawater were removed as possible cross-contamination. All detections that met the read-count criterion were ≥1.0 copies/L: the lowest concentration among the retained detections was 1.07 copies/L (Hypomesus nipponensis at Site 17, 10 reads). The concentration criterion therefore removed no additional detections.

**Supplementary Method-3: Library preparation for comparing the detection performance of MiSebastes-J and the original MiSebastes primer sets**

To compare the detection performance of the two *Sebastes*-specific primer sets, libraries were prepared with both MiSebastes-J and the original MiSebastes primer set (Min et al., 2021) for eDNA samples from 16 of the 49 sampling sites (site IDs [5, 6, 12, 13, 15, 18, 22, 25, 26, 27, 28, 38, 39, 40, 41, and 42]), spanning all five sea regions. The first-round PCR with MiSebastes followed the same reaction composition and thermal profile as that with MiSebastes-J (Methods 2.3). For each primer set, four PCR blanks containing sterile distilled water instead of template DNA were prepared. The second-round PCR, purification and sequencing followed Supplementary Method 1; the target amplicon size was 336 bp for MiSebastes-J and 337 bp for MiSebastes. Bioinformatic processing and OTU screening followed the same procedures as for the main dataset (Methods 2.4 and 2.5.1).

**Supplementary Result-1: Detection performance of MiSebastes-J and MiSebastes**

In the comparison using 16 samples, MiSebastes-J yielded 13 OTUs, all of which were assigned to the genus *Sebastes*. MiSebastes yielded 10 OTUs, comprising 9 *Sebastes* OTUs and *Sebastiscus marmoratus*, a taxon closely related to but outside the genus *Sebastes* (Table S4). The normalization of the melting temperature (*T*_m_) between the primer pair likely contributed to the more universal detection in MiSebastes-J assay, and the increase from one to two mismatches with the *Sebastiscus marmoratus* sequence likely enhanced specificity. These results indicate that MiSebastes-J achieves comparable or higher resolution within the genus *Sebastes* in Japan, while excluding non-target congeneric taxa.

**Supplementary Result-2: Taxonomic assignments of *Sebastes* OTUs**

**MiFish**. Four of the 267 fish OTUs were assigned to *Sebastes*. One matched a single species (*S. minor*), whereas each of the remaining three matched two or more congeneric species with 100% sequence identity (*S. inermis* and *S. glaucus*; *S. inermis*, *S. pachycephalus* and other congeners; *S. vulpes* and *S. trivittatus*), indicating limited taxonomic resolution of the MiFish target region within this genus. These four OTUs were merged into a single genus-level OTU during screening (criterion 2 in Section 2.5.1 of the main text). The genus-level OTU made *Sebastes* one of the most widely detected genera, alongside *Hexagrammos*.

**MiSebastes-J**. The MiSebastes-J assay resolved 14 *Sebastes* OTUs. Twelve had a single species as their best match (99.3–100% sequence identity) in the NCBI nucleotide database. One OTU matched both *S. hubbsi* and *S. longispinis* with 100% identity and was provisionally assigned to *S. hubbsi* because this species is widely distributed in Japanese waters, whereas *S. longispinis* is rare (Yamada et al., 2007; Kai, Park & Nakabo, 2012). Another OTU matched six congeners with ≥98.5% sequence identity, including *S. itinus*, the only one of these species reported from Japanese waters (Nakabo, 2013); the others (*S. variabilis*, *S. ciliatus*, *S. polyspinis*, *S. reedi*, and *S. crameri*) occur in the northeastern Pacific and the Bering Sea. This OTU was therefore provisionally assigned to *S. itinus*. Three of the 12 OTUs with a single best-matching species (*S. inermis*, *S. pachycephalus*, and *S. vulpes*) corresponded to species complexes for which species-level identification was uncertain: the *S. inermis* complex, which also includes *S. cheni* and *S. ventricosus* (Kai & Nakabo, 2008); the *S. pachycephalus* complex, which also includes *S. nudus* (Kai et al., 2011); and the *S. vulpes* complex, which also includes *S. zonatus* (Muto et al., 2019). Because reference sequences were unavailable for some members of these complexes, the corresponding OTUs were provisionally labeled using the species names returned by the database matches. Of the 14 OTUs, 11 were assigned to individual species, including two provisional assignments based on known geographic distributions, and three were assigned to species complexes.

**TABLE S2.1**

The sequence of internal standard DNA used for MiFish metabarcoding. Bold letters indicate the primer binding sites. Underlined letters are artificial sequences.

| Name | Sequence 5´-3´ |
| --- | --- |
| MiFishIC-2 | **GTCGGTAAAACTCGTGCCAGC**TTACGTGGCATGAACTCAGGT-  CCTAGTTGATAACTACCGGCGTAAAGAGTGGTTATGGAAAATAT-  TTAATAAAGCCGAACACCCCCTCAGCCGTCATACGCACCTGGG-  AGCACGAAGACCTACCGCGAAAGCAGCTTTAATTATGCCTCCT-  GACGGTACTGGACATGGC**CAAACTGGGATTAGATACCCCACTATG** |

**TABLE S2.2**

The 2nd PCR primers used for Illumina MiSeq sequencing. The Illumina sequencing adaptors (italic) and the eight-bp identifier indices (“XXXXXXXX” in the below primer sequences) were combined.

| Usage | Sequence 5´-3´ |
| --- | --- |
| Forward primer | *AATGATACGGCGACCACCGAGATCTACA*-XXXXXXXX-ACACTCTTTCCCTACACGACGCTCTTCCGATCT |
| Reverse primer | *CAAGCAGAAGACGGCATACGAGAT*-XXXXXXXX-GTGACTGGAGTTCAGACGTGTGCTCTTCCGATCT |

**TABLE S2.3**

Summary of the operational taxonomic units (OTUs) with the number of detection sites and detection read counts for each OTU from 17 eDNA samples analyzed by using MiSebastes-J and MiSebastes. Bold letters indicate OTUs uniquely detected by each primer set. Samples from site ID 5, 6, 12, 13, 15, 18, 22, 25, 26, 27, 28, 38, 39, 40, 41, and 42 were used.

| MiSebastes-J (This study) | | | | MiSebastes (Min et al. 2021) | | | |
| --- | --- | --- | --- | --- | --- | --- | --- |
|  | Site | | Read |  | Site | | Read |
| OTU | count | | count | OTU | count | | count |
| *Sebastes pachycephalus* | | 11 | 175,059 | *Sebastes pachycephalus* | | 8 | 29,388 |
| *Sebastes taczanowskii* | | 7 | 135,362 | *Sebastes taczanowskii* | | 6 | 188,190 |
| *Sebastes schlegelii* | | 6 | 32,686 | *Sebastes schlegelii* | | 7 | 39,854 |
| *Sebastes inermis* | | 5 | 11,572 | *Sebastes inermis* | | 4 | 81,646 |
| *Sebastes trivittatus* | | 3 | 9,609 | *Sebastes steindachneri* | | 3 | 542 |
| *Sebastes vulpes* | | 3 | 5,726 | *Sebastes trivittatus* | | 2 | 5,826 |
| *Sebastes steindachneri* | | 3 | 296 | *Sebastes vulpes* | | 2 | 26,566 |
| ***Sebastes glaucus*** | | **2** | **6,566** |  | |  |  |
| *Sebastes oblongus* | | 1 | 115 | *Sebastes oblongus* | | 1 | 7,091 |
| *Sebastes minor* | | 1 | 96 | *Sebastes minor* | | 1 | 151 |
| ***Sebastes owstoni*** | | **1** | **381** |  | |  |  |
| ***Sebastes hubbsi*** | | **1** | **202** |  | |  |  |
| ***Sebastes itinus*** | | **1** | **41** |  | |  |  |
|  | |  |  | ***Sebastiscus marmoratus*** | | **1** | **6,055** |
