## Appendix S3 for "Contrasting biogeographic patterns of *Sebastes* rockfishes and broader fish assemblages along northern Japan"

**Table of contents**

- Table S3.1: Indicator species analysis of *Sebastes* OTUs associated with sites north and south of the Tsugaru Strait.
- Table S3.2: Results of the breakpoint analysis along each coastal transect.
- Table S3.3: Robustness of the association between the Tsugaru partition and assemblage composition to sampling year.

**TABLE S3.1**

Indicator species analysis for the 14 *Sebastes* OTUs detected by MiSebastes-J metabarcoding, testing association with sites north versus south of the Tsugaru Strait (*n* = 43 sites; 22 north, 21 south). Species are ordered by the group-equalised point-biserial correlation coefficient (*r*_g_).

Note: *r*_g_, group-equalised point-biserial correlation coefficient computed with the *indicspecies* package (De Cáceres & Legendre 2009) using 999 permutations. BH, Benjamini–Hochberg correction for multiple testing across the 14 OTUs. North and South give the number of sites at which each OTU was detected. Significant codes: ****p* < 0.001, ***p* < 0.01, **p* < 0.05.

| Species | Group | *r*_g_ | *p* (BH) | North (*n* = 22) | South (*n* = 21) |
| --- | --- | --- | --- | --- | --- |
| *S. pachycephalus* | South | 0.684 | 0.007** | 5 | 19 |
| *S. taczanowskii* | North | 0.659 | 0.007** | 15 | 1 |
| *S. schlegelii* | North | 0.495 | 0.014* | 15 | 4 |
| *S. inermis* | South | 0.491 | 0.009** | 1 | 10 |
| *S. trivittatus* | North | 0.358 | 0.134 | 5 | 0 |
| *S. vulpes* | North | 0.316 | 0.259 | 4 | 0 |
| *S. steindachneri* | North | 0.271 | 0.432 | 3 | 0 |
| *S. glaucus* | North | 0.218 | 0.663 | 2 | 0 |
| *S. hubbsi* | South | 0.156 | 0.663 | 0 | 1 |
| *S. oblongus* | South | 0.156 | 0.663 | 0 | 1 |
| *S. thompsoni* | South | 0.156 | 0.663 | 0 | 1 |
| *S. itinus* | North | 0.153 | 1.000 | 1 | 0 |
| *S. minor* | North | 0.153 | 1.000 | 1 | 0 |
| *S. owstoni* | North | 0.153 | 1.000 | 1 | 0 |

**TABLE S3.2**

Results of the breakpoint analysis along each coastal transect. Every gap between latitudinally adjacent sites was taken as a candidate breakpoint, and the site set was split there and tested by PERMANOVA. *Sebastes* and total fish assemblages were analyzed as Hellinger-transformed read counts (Bray–Curtis) or presence–absence (Jaccard), with 9,999 permutations. The candidate giving the highest pseudo-*F* is reported as the estimated breakpoint. Okhotsk sites are excluded because they do not lie on either transect.

Note: Breakpoint, midpoint latitude between the two sites bounding the best split. Between sites, IDs of those two sites (southern–northern; see Figure 1). *R*², proportion of variation explained by the partition. Global *p*, permutation test of the maximum pseudo-*F* with the breakpoint scan repeated for each of 9,999 permutations. Significant codes: ****p* < 0.001, ***p* < 0.01.

| Index | Assemblage | Transect | *n* | Breakpoint (°N) | Between sites | Pseudo-*F* | *R*^2^ | Global *p* |
| --- | --- | --- | --- | --- | --- | --- | --- | --- |
| Bray-Curtis | *Sebastes* | Sea of  Japan | 21 | 41.341 | 22–23 | 28.52 | 0.600 | <0.001*** |
|  | *Sebastes* | Pacific | 16 | 41.476 | 35–36 | 13.00 | 0.482 | <0.001*** |
|  | Total fish | Sea of  Japan | 21 | 41.341 | 23–24 | 10.20 | 0.349 | <0.001*** |
|  | Total fish | Pacific | 16 | 41.661 | 35–36 | 13.04 | 0.482 | <0.001*** |
| Jaccard | *Sebastes* | Sea of  Japan | 21 | 41.341 | 22–23 | 10.16 | 0.348 | <0.001*** |
|  | *Sebastes* | Pacific | 16 | 41.476 | 13–35 | 4.06 | 0.225 | 0.001** |
|  | Total fish | Sea of  Japan | 21 | 41.341 | 22–23 | 9.24 | 0.327 | <0.001*** |
|  | Total fish | Pacific | 16 | 41.661 | 35–13 | 3.33 | 0.192 | 0.001** |

**TABLE S3.3**

Robustness of the association between the Tsugaru partition and assemblage composition to sampling year and to a continuous latitudinal gradient. Because sites north and south of the strait were sampled in partly different years (north, 2017–2021; south, 2021–2022), the Tsugaru partition was tested using all sites and only the sites sampled in 2021. The 2021 subset comprised 8 northern and 12 southern sites. All tests are PERMANOVAs with 9,999 permutations. Significant codes: ****p* < 0.001.

| Index | Assemblage | Test | n | *F* | *R²* | *p* |
| --- | --- | --- | --- | --- | --- | --- |
| Bray-Curtis | *Sebastes* | Tsugaru (all sites) | **43** | **34.42** | **0.456** | **<0.001***** |
| Bray-Curtis | ***Sebastes*** | **Tsugaru (2021 only)** | **21** | **15.42** | **0.448** | **<0.001***** |
| Bray-Curtis | Total fish | Tsugaru (all sites) | 43 | 10.74 | 0.208 | <0.001*** |
| Bray-Curtis | **Total fish** | **Tsugaru (2021 only)** | **21** | **8.25** | **0.303** | **<0.001***** |
| Jaccard | *Sebastes* | Tsugaru (all sites) | 43 | 20.44 | 0.333 | <0.001*** |
| Jaccard | ***Sebastes*** | **Tsugaru (2021 only)** | **21** | **10.60** | **0.358** | **<0.001***** |
| Jaccard | Total fish | Tsugaru (all sites) | 43 | 9.75 | 0.192 | <0.001*** |
| Jaccard | **Total fish** | **Tsugaru (2021 only)** | **21** | **6.50** | **0.255** | **<0.001***** |
